# Ancient *Prdm9* linked to the house mice *t* haplotype supergene lowers fertility in both sexes

**DOI:** 10.64898/2026.12.11.773417

**Authors:** Salomé Friry, Andri Manser, Jasmin Cichy, Linda Odenthal-Hesse, Anna K. Lindholm

## Abstract

Meiotic recombination is a fundamental feature of sexually reproducing species, but how recombination is controlled is not fully understood. In most mammals, the PRDM9 protein plays a crucial role in recombination, but erodes its coding *Prdm9* allele in the process, impairing its function. The intragenomic Red Queen model, in which a turnover of *Prdm9* alleles with different target sequences replaces one another after target erosion, could maintain recombination. However, empirical evidence of negative selection on ancient *Prdm9* alleles from natural systems remains scarce. Here, we test the prediction that an old *Prdm9* allele carries fertility costs by measuring reproductive costs of an old allele, *Prdm9^mmt1^*, that has been associated with the *t* haplotype, an old (>2 mYa) non-recombining supergene and meiotic driver in house mice (*Mus musculus*), sheltering it from selection. We show that *Prdm9^mmt1^*/*Prdm9^mmt1^* females were subfertile and had 30% smaller litter sizes, reducing their monthly reproductive rate to half that of ++ females. Although fertile, the heterozygous *Prdm9^mmt1^*/*Prdm9^+^* males have slightly reduced sperm numbers, an effect that cannot be explained by the known action of the *t*-haplotype. *Prdm9^mmt1^*/*Prdm9^mmt1^* males have strongly reduced sperm numbers, smaller testes, and no fertility. Consistent with the intragenomic Red Queen model, our study provides evidence that older *Prdm9* alleles reduce gamete numbers and offspring production. *Prdm9^mmt1^* could serve as a new model to investigate the role of *Prdm9* in meiotic recombination and the evolution of *Prdm9* allelic diversity.

**Article summary:** We tested the *Prdm9* intragenomic Red Queen model by measuring fertility costs of an ancient *Prdm9* allele that has been maintained in populations of house mice for longer than usual thanks to its association with a gene driver called *t* haplotype. In line with the Red Queen model, we find severe fertility costs in both males and females that go far beyond what we would expect from *t*-related action alone.

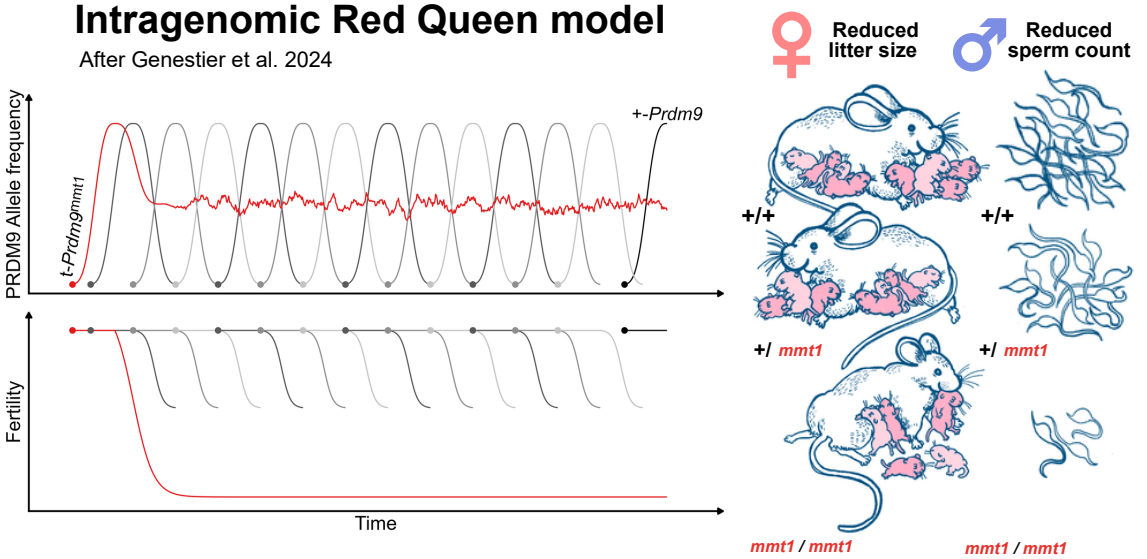

## Introduction

Meiotic recombination is a fundamental feature of sexually reproducing species, playing a key role in generating new combinations of parental genes, thereby facilitating adaptation (Felsenstein 1974; Otto and Lenormand 2002). Mechanistically, recombination is initiated by the formation of double-strand breaks (DSBs), which can be repaired by crossovers that exchange genetic material between homologous chromosomes. Crossovers are essential for the correct segregation of homologues, and their failure can lead to aneuploidy and the production of inviable gametes. For many eukaryotes and mammals, the distribution of crossovers in the genome is not random (Jeffreys et al. 2001) but occurs in discrete areas called recombination hotspots (Kauppi et al. 2004). The positioning of hotspots varies greatly yet holds evolutionary consequences as it affects the extent of genetic shuffling along chromosomes (Veller et al. 2019). Thus, understanding the mechanisms governing recombination and the evolution of the recombination landscape is fundamental to understanding meiosis and its potential consequences for fertility.

In most mammals, including mice (*Mus musculus*), the *Prdm9* gene plays a crucial role in meiotic recombination, by facilitating homology search and pairing and genetic shuffling (Baudat et al. 2010; Borde and De Massy 2013; Biot et al. 2024; Genestier et al. 2024). *Prdm9* encodes a zinc-finger protein that binds to specific target sequences from a common recognition pattern that is defined by the *Prdm9* zinc-finger array (ZFA) (Baudat et al. 2010; Striedner et al. 2017). Once bound, the PRDM9 protein trimethylates surrounding histones (Hayashi et al. 2005; Powers et al. 2016) to recruit the double-strand break (DSB) machinery near the target site (Lange et al. 2016; Diagouraga et al. 2018; Grey et al. 2018). If PRDM9 proteins simultaneously bind to symmetrically located sites, repair from the homologue sequence leads to the formation of a crossover (Lichten and Goldman 1995; Borde and De Massy 2013; Biot et al. 2024). However, when PRDM9 binding is asymmetrical, crossovers are not formed, and repair is instead made from the sister chromatid (Li et al. 2019). In both cases, given that PRDM9 targets often overlap with DSBs (Li et al. 2019), their repair results in the conversion of these target sequences, lowering their original affinity to the PRDM9 protein (Boulton et al. 1997; Jeffreys and Neumann 2005; Jeffreys et al. 2013). This “self-destructive” phenomenon called erosion leads to transmission distortion of the *Prdm9* allele, and the progressive inactivation of the binding sites of a given PRDM9 protein.

Erosion gives rise to a paradox, as *Prdm9* alleles with inactivated targets could presumably no longer fulfil their roles in recombination and meiosis, resulting in lowered fertility (Boulton et al. 1997; Úbeda and Wilkins 2011). A simulation model of *Prdm9* evolutionary dynamics indicates that following their erosion, the proportion of *Prdm9* active sites is expected to decrease along with their carrier’s fertility (Genestier et al. 2024). As a solution, the *Prdm9* intragenomic Red Queen model (Van Valen 1974; Úbeda and Wilkins 2011) posits that a fast turnover of *Prdm9* alleles could maintain recombination. Several aspects of this model are supported by empirical observations. First, *Prdm9* DNA-binding domain, a ZFA, is encoded by a rapidly mutating satellite. Thus, *Prdm9* alleles differ in their coding sequence and ZFA repeat number (Oliver et al. 2009; Thomas et al. 2009; Baudat et al. 2010; Berg et al. 2010; Buard et al. 2014; Kono et al. 2014) in a way that each allele conveys a distinct common recognition pattern to its proteins. Novel *Prdm9* zinc-finger combinations recognize different hotspots: for example, replacement of mouse *Prdm9* with a humanized allele changes hotspot location (Davies et al. 2016). Thus, proteins of novel *Prdm9* alleles can find novel targets already present by chance in the genome, presumably restoring recombination hotspots and fertility, thereby providing an advantage compared to old, eroded alleles, and enabling a turnover at the *Prdm9* locus. Further indirect support is that *Prdm9*’s rapidly mutating satellite is more frequently subjected to non-synonymous, rather than synonymous substitutions, indicative of positive selection (Oliver et al. 2009; Buard et al. 2014). These substitutions allow for the rapid accumulation of novel zinc-finger combinations (Jeffreys et al. 2013). Furthermore, fine-scale recombination landscapes diverge between closely related species, such as humans and chimpanzees (Auton et al. 2012). In house mice, divergence in both broad and fine-scale recombination rates between distinct subspecies and populations also supports the rapid evolution of their recombination landscapes (Wooldridge and Dumont 2022). Indeed, *Prdm9* is one of the most diverse loci in mice (Kono et al. 2014; Vara et al. 2019). Lastly, non-functional *Prdm9* alleles lead to sterility. In *Prdm9*-knockout mice of both sexes, meiotic arrest occurs at the pachytene stage (Hayashi et al. 2005), although not in all strains (Mihola et al. 2009).

Evidence of fertility costs in carriers of old *Prdm9* alleles in nature would provide direct support for the Red Queen model. Here, we use the *t* haplotype in house mice, a natural structural variant of chromosome 17, that shows strong male meiotic drive. The *t* haplotype uses a poison-antidote system to disable non-*t* sperm motility during spermatogenesis (Herrmann et al. 1999; Burt and Trivers 2008). Thought to have evolved up to 3 million years ago (Silver 1985; Morita et al. 1992; Kelemen and Vicoso 2018; Swanepoel et al. 2025), the *t* haplotype is made of several inversions preventing local recombination and experiencing reduced purifying selection (Silver and Artzt 1981; Swanepoel et al. 2025). One of these inversions contains the *Prdm9* gene (Forejt 1981). In contrast to other known *Prdm9* alleles in mice, the *Prdm9^mmt1^* allele has a smaller ZFA, and occurs as a single copy in all known *t* haplotypes in all subspecies (Kono et al. 2014; AbuAlia et al. 2024). Overall, the linkage of *Prdm9^mmt1^* to the *t* haplotype took place earlier than the predicted timescales over which erosion should have resulted in its genome-wide inactivation (Lesecque et al. 2014), suggesting that linkage to the *t* haplotype protected it from purifying selection. The *Prdm9^mmt1^ allele* could be exceptionally old, giving an opportunity to test fertility costs associated with carrying an old *Prdm9* allele. Previous work has shown that t haplotypes are associated with severe homozygous costs: either males are sterile (sterile variants), or all homozygous embryos die (lethal variants) (Chesley and Dunn 1936). So far, these fertility costs have been assumed to be the result of the drive mechanism. Homozygous male sterility has been believed to be the result of gene dosage dysregulation, with two copies of distorters thought to be so harmful to sperm motility that male sterility is the result (Lyon 1984; Lyon 1986) but this has not been confirmed.

An alternative explanation is that fertility loss in *t* homozygotes results from two copies of a dysfunctional *Prdm9* allele, akin to *Prdm9* knockout mice with meiotic arrest. We hypothesize that *Prdm9* dosage, rather than distorter dosage, could contribute to sterility by impairing meiotic success. In this case, we predict that not only males, but also females, will show signs of fertility loss with increasing dosage of the *t*-specific *Prdm9^mmt1^*, measured in offspring production and sperm numbers. Here, we used data from a breeding colony to confirm the association of the *Prdm9^mmt1^* allele with the *t* haplotype, and quantify and compare the fertility of male and female house mice *Mus musculus domesticus* with 0, 1 or 2 copies of *Prdm9^mmt1^*, within *t^w2^*, a non-lethal *t* haplotype variant. To gain power, we use longitudinal within-pair measures of reproductive output and control for age-related effects. Using a cross-sectional design, we further quantified sperm number and mass of gamete-producing tissue in males.

## Material & Methods

### Strain and *Prdm9* variant

We studied *t^w2^* (Mouse Genome Database MGI:1856569;(Baldarelli et al. 2024)) obtained from Serr et al. (2019) as a single founder on a background of wild-derived, outbred house mice of the Alin: ILL strain (MGI:7579052). The *t^w2^*, like all other tested *t* variants, has been reported to carry the *Prdm9^mmt1^* allele, henceforth referred to as *t-Prdm9^mmt1^* (Kono et al. 2014; AbuAlia et al. 2024). We confirmed (below) that *t^w2^* in our strain carries *Prdm9^mmt1^.* We call *Prdm9* alleles not associated with the *t* haplotype as *Prdm9^+^,* thus wildtype alternatives to the *t* haplotype are +-*Prdm9^+^* or simply +.

#### PCR Amplification of Prdm9 Exon 12 (Zinc Finger Array)

The full-length zinc finger array (ZFA) region within *Prdm9* exon 12 was amplified from DNA isolated by phenol-chloroform extraction by long-range, high-fidelity PCR Amplification in AJJ PCR buffer (Jeffreys et al. 1990), and a dual-polymerase system consisting of Thermo Taq DNA polymerase (EP0405, 0.025 U/µL) and Stratagene Pfu DNA polymerase (600159, 0.0033 U/µL). Amplification of the repetitive ZFA region was performed in 15 µL reactions using 40 ng of genomic DNA; the forward primer *Prdm9 ZFA-L_F* (5′-GAAAGTAAGAGAACTGTGGAAGAGCTCAGAA-3′) and reverse primer *Prdm9 ZFA-L_R* (5′-GAGATGTGGTTTTATTGCTGTTGGCTTTCTC-3′) from (Kono et al. 2014) were used. Cycling conditions included an initial denaturation at 96°C for 1.5 min, followed by 33 cycles of denaturation at 95°C for 15 sec, annealing at 55°C for 20 sec, and extension at 70°C for 2 min. A final extension step at 70°C for 5 min was included. 7µl of PCR products were visualised on 1% agarose gels to assess amplification success and fragment size. To resolve potential heterozygous alleles as only a single band was present, 5µl of the remaining PCR product were purified using Exonuclease I (NEB) and Shrimp Alkaline Phosphatase (USB). 2µl of the purified products were cloned using the Invitrogen TOPO™ TA Cloning™ Kit with pCR™2.1-TOPO™ (Life Technologies, Cat. No. K450002), following the manufacturer’s protocol. Colonies were picked, denatured in 10 µl of HPLC water at 95°C for 10 min, and centrifuged at 1 min for 5000 g. 1.5 µl of the supernatant are tranferred into 15 µl 1x AJJ PCR buffer as above and cycled for 30 cycles, after initial denaturation at 96°C for 1 min, 30 seconds, the cycling conditions for colony check PCR were, denaturation at 96°C for 15 sec, annealing at 60°C for 20 sec, and extension at 70°C for 2 min. A final extension step at 70°C for 5 min was included. Again, 7 µl were checked on a 1% Agarose gel, and 5 µl were purified using Exonuclease and Shrimp Alkaline Phosphatase as before. For each individual, a minimum of eight independent clones were selected for sequencing to ensure both alleles were captured, which was especially important in this case of identical variants.

#### Sanger Sequencing, Sequence Assembly and Analysis

Sequencing reactions were performed using the BigDye Terminator v3.1 Cycle Sequencing Kit. A 10 µL reaction mix was prepared per well with: 5.25 µL nuclease-free water, 0.5 µL 2.5× BigDye, 1.75 µL 5× sequencing buffer, and 0.5 µL 10 mM primer (vector-specific primers 13F and 13R). The reaction mix was combined with 2 µL of purified cloned insert DNA. Cycling was performed on a Veriti PCR machine: initial denaturation at 96°C for 1 min, followed by 25 cycles of 95°C for 10 sec, 55°C for 15 sec, and 60°C for 4 min, with a final cooling step to 12°C. Sequencing products were purified using the X-Terminator Kit (Life Technologies), with 50 µL of X-terminator/SAM solution added per reaction. Plates were sealed and shaken at 2000 rpm for 30 min on a micro-mixer to ensure bead dispersion. Purified Sequencing products were analysed on an ABI 3130xl Genetic Analyser.

Forward and reverse sequencing reads were imported into Geneious Prime and assembled *de novo* using the highest-sensitivity settings. Reads were manually trimmed to remove low-quality terminal regions and to retain only the *Prdm9* exon 12 sequence. Consensus sequences were generated and compared to known *Prdm9* alleles in the NCBI GenBank database to identify and characterise zinc finger array variants.

### Animals and husbandry

Sexually mature males and females of genotypes +/+, +/*t-Prdm9^mmt1^* or *t-Prdm9^mmt1^/t-Prdm9^mmt1^* were paired in Makrolon type III cages of dimensions (425 × 266 × 155 mm) until crosses were stopped. Breeding crosses were terminated for a variety of reasons: when no more offspring were needed from the cross, when the female failed to produce offspring or showed reproductive senescence, or in case of aggression between the breeding pair. Cages were provided with thick bedding (SAFE 3/4-S, JRS Schweiz AG), multiple layers of cardboard and cardboard rolls, with paper towels as nesting material. Mouse and rat maintenance diet (Provimi Kilba AG) was provided as food. Environmental conditions include a 14L:10D light cycle and a constant temperature between 22-24 °C. We recorded the date of birth and the number of live and dead pups at birth. Only 0.38% of pups were found dead (23/594, from 23 litters across 19 mating pairs). At 13 days after birth (using the date of birth as day 1), a tissue sample was taken with an ear punch. The presence and dosage of the *t* haplotype was determined by the markers *Hba-ps4 and Vil2* (Schimenti & Hammer 1990; Charron et al. 2019). At 23 days, pups were weaned and group housed with brother or sister littermates. Gentle handling techniques were used to transfer animals.

### Data collection: Measuring female and male fertility costs

We used breeding data from a lab colony of house mice to quantify male and female fertility costs, resulting in a dataset of 130 crosses (Table 1), producing a total of 3970 pups from 566 litters. We used this data to examine the effect of maternal and paternal genotypes on fertility traits. We recorded parental age when crosses were set up as well as when litters were born. Mean age of males and females at pairing was 77.1 ± 60.5 and 79.62 ± 44.8 days, respectively. On average, our breeding crosses spent 177.15 ± 89.51 days, or 5.82 ± 2.94 months, together until their termination. However, birth date and parental age data could not be determined for 35 wild-caught mice, from a total of 35 crosses.

**Table 1:**
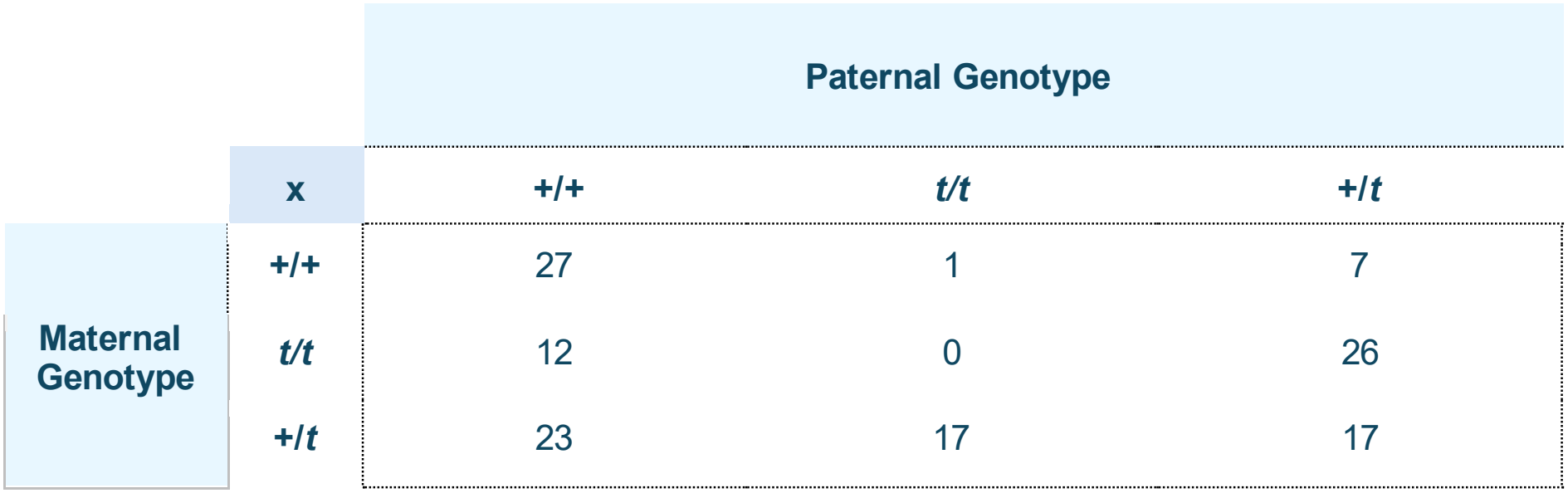
Number of experimental breeding crosses for each parental genotype combination.

As the main fertility measurement, we calculated the reproductive rate of each breeding cross as the total number of offspring the pair produced divided by the total duration the pair had the opportunity to breed, either from the start of the cross until its end, or until the birth of the final litter in cases where the male was removed whilst the female was pregnant with their last litter. Breeding crosses that did not produce any offspring (N=26) were included in the reproductive rate measurement. We also analyzed litter size at birth and measured the reproductive schedule of each cross, for those that produced offspring, using the latency to birth of their first litter, and the interbirth interval, which could only be calculated for crosses that produced at least 2 litters (N=91).

### Data collection: Male testis weight and sperm count

We additionally generated males of different genotypes within litters from experimental crosses of +/*t-Prdm9^mmt1^* and +/+ males with +/*t-Prdm9^mmt1^* and *t-Prdm9^mmt1^*/*t-Prdm9^mmt1^* females. From 37 to 57 days of age, males were single housed in Makrolon type II cages of dimensions (220 x 160 x 140 mm) allowing them to develop without dominance / subordinance interactions with brother cagemates. At 57 days of age, males were euthanized with carbon dioxide and promptly dissected. First, male testes were extracted from the scrotum and weighed to the nearest mg (Mettler Toledo balance, AG104). Then, we conducted a live sperm extraction from the male’s cauda epididymis. Both epididymides were removed and transferred to a pre-warmed (37 °C) 10-ml beaker containing 1 ml (1000 µL) of modified human tubal fluid (mHTF) medium (Irvine Scientific, Catalog ID: 90,126, containing sodium chloride, potassium chloride, magnesium sulphate, potassium phosphate, calcium chloride, sodium bicarbonate, HEPES, glucose, sodium pyruvate, sodium lactate, gentamicin and phenol red) with 5 mg/ml of bovine serum albumin to nourish sperm and reduce their adhesion to glass slides (BSA; Sigma-Aldrich). Each epididymis was then cut open three times and incubated for 10 minutes at 37°C to allow sperm to flow out. Then, the epididymides were removed, and the beaker was briefly vortexed to homogenize sperm distribution within the leftover medium. A sample of 100 µL was taken from the beaker with a pipette and diluted 1:8 using 37°C warm (mHTF) medium. After a brief vortex, two sub-samples of 28 µL each were transferred into pre-warmed Leja sperm slide chambers for analysis (Leja 2 chamber slides, 100 µm depth). Samples with low opacity were not diluted, as pilot studies showed that dilution led to failed sperm counts from too few sperm. The Leja slide was placed on a heating stage (37 °C) under an Olympus CX41 phase-contrast microscope. Live sperm were analyzed at 40 × magnification with the MouseTraxx program (Mouse Traxx, Hamilton Thorne, Beverly, MA, USA) using the standard analysis setup for mice and appropriately adjusting the dilution of each sample. For two chambers of a slide, 5 measurements were taken at randomly chosen fields of view, from which the software calculated total sperm concentrations. In total, sperm samples, testis weight and body weight were obtained from 59 males with the following genotypes: 20 +/+, 25 +/*t-Prdm9^mmt1^* and 14 *t-Prdm9^mmt1^*/*t-Prdm9^mmt1^.* This study was conducted under permit 33746 of the Veterinary Office of the Kanton of Zurich.

### Statistical analysis

All statistical analyses were carried out in R (version V4.2.2, R Core Team 2023) and RStudio (RStudio Team 2015; R Core Team 2018). We fitted generalized linear mixed models (GLMMs) with the packages “lme4” (Bates et al. 2015) and “glmmTMB” (Brooks et al. 2017) using REML. We assessed model assumptions and overdispersion using the “DHARMa” package (Hartig 2016). The effect of genotype was estimated in each model with +/+ as the reference level, and model predictions are presented in the text.

#### Measuring fertility costs

To investigate the influence of male and female genotype on fertility, we used two separate datasets: one based on individual litters, and one based on the breeding crosses. We did not find any evidence for interactive effects between male and female genotype, as additive models always outperformed interactive models. This suggests that reproductive output variables are not affected beyond the effects of the individual parental genotypes.

Using the breeding cross data set, we analyzed the reproductive rate as the total number of offspring produced per cross, as a function of paternal and maternal genotype and age, correcting for the varying duration of the cross (in months) with an offset variable, using a GLM with a log-link and a negative-binomial error distribution. To overcome the problem that crosses including *t-Prdm9^mmt1^*/*t-Prdm9^mmt1^* males never produced offspring, leading to partial separation (Lesaffre and Albert 1989), we added “1” as the total offspring value for a single randomly picked cross of each cross-combination involving *t-Prdm9^mmt1^*/*t-Prdm9^mmt1^* males.

Using the same predictors, we then ran an additional model on the log-transformed latency to first birth using a linear model with a Gaussian error distribution.

Using the individual litter dataset, we analyzed litter size as a function of paternal and maternal genotype and age at each litter’s birth date with cross ID as a random factor, using a GLM with a Poisson distribution. Using the same predictors, we then ran an additional model on the log-transformed interbirth interval with a Gaussian error distribution.

#### Male reproductive physiology

To measure the impact of male genotype on sperm concentration and paired testis weight, we fitted a linear model with a Gaussian error distribution using the log-transformed testis weight and sperm concentration measurements (one from each slide chamber) as response variables. Our fixed predictor was male genotype. For the sperm concentration model, we accounted for the repeated sperm concentration measurements by including animal ID nested into the cross ID as a random factor. For the testis weight model, cross ID was the only random factor. Note that we did not include or correct for male body weight in our analyses, as they did not explain relevant variation in testis weight (ΔAIC= 0.03 between models including and excluding body weight).

## Results

### Female and male fertility costs

#### Female reproductive rate and litter size

Crosses with *t-Prdm9^mmt1^*/*t-Prdm9^mmt1^*, +/*t-Prdm9^mmt1^,* and +/+ females produced 2.9, 6, and 7.4 pups per month, respectively (Fig. 1.a.). Hence, *t-Prdm9^mmt1^*/*t-Prdm9^mmt1^* females had 61% fewer pups per month than +/+ (z= −4.92, p= <0.001). Crosses with +/+ and +/*t-Prdm9^mmt1^* females did not differ in monthly reproductive rates (z= −1.29, p= 0.20).

**Figure 1.**
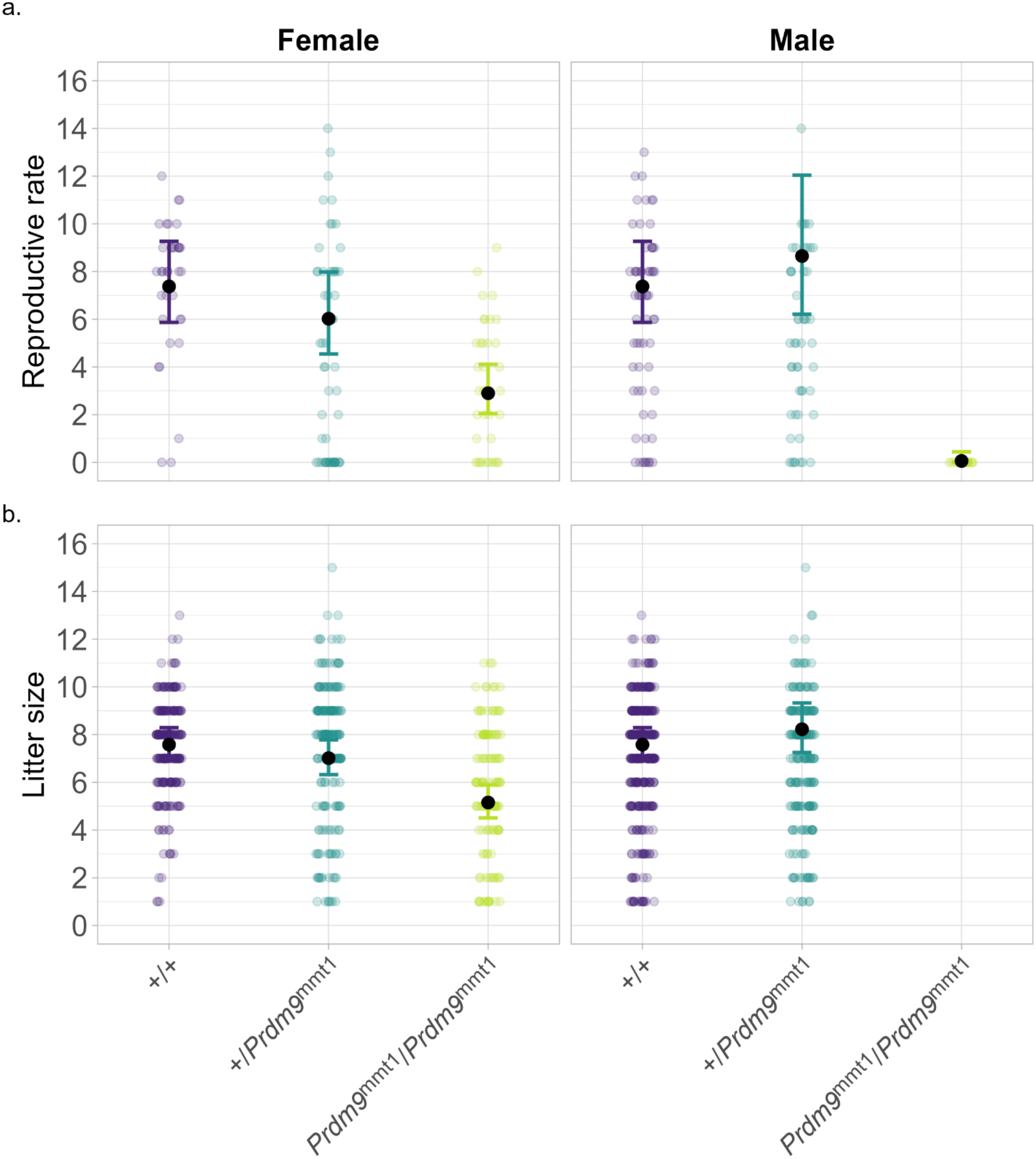
Monthly reproductive rate (a.) and litter size (b.) for males and females as a function of *Prdm9* genotype. Raw data are shown as jittered points, and model predictions as points with error bars indicating 95% confidence intervals.

Litters from *t-Prdm9^mmt1^*/*t-Prdm9^mmt1^,* +/*t-Prdm9^mmt1^* and +/+ females averaged 5.1(N=131 litters), 7.0 (N=194 litters) and 7.5 pups (N=241 litters), respectively (Fig. 1.b.). Thus, *t-Prdm9^mmt1^*/*t-Prdm9^mmt1^* females produced 32% fewer pups per litter than +/+ (z= −5.23, p= <0.001). Female +/+ and +/*t-Prdm9^mmt1^* did not differ in litter sizes (z=-1.26, p=0.21).

#### Male reproductive rate and litter size

Crosses involving *t-Prdm9^mmt1^*/*t-Prdm9^mmt1^* males never produced any offspring. We had a total of 18 crosses with *t-Prdm9^mmt1^*/*t-Prdm9^mmt1^* males, paired with 1 +/+ and 17 *+/t-Prdm9^mmt1^* females, of which 7 females were known to be fertile, as they had reproduced with a previous mate; thus female infertility could be ruled out. While *t-Prdm9^mmt1^*/*t-Prdm9^mmt1^* males had null reproductive rates (z= −4.72, p= <0.001) and litter sizes, +/+ and +/*t-Prdm9^mmt1^* did not differ (z=1.04, p=0.3), with respectively 7.4 and 8.6 pups per month (Fig. 1A) and produced litters of comparable sizes (z=1.38, p=0.17), averaging 7.5 (N=358 litters) and 8.2 (N=208 litters) pups (Fig. 1.b.). Although rare, 8 out of 112 crosses with +/+ or +/*t-Prdm9^mmt1^* males had no offspring, and in 5/8 of these crosses, the females were *t-Prdm9^mmt1^*/*t-Prdm9^mmt1^*.

#### Effect of age

Although controlling for reproductive senescence did not affect our conclusions, there was an optimal age of around 165 days old, at which females maximize the size of their litter (z=-2.69, p=<0.01) (Fig. 2), and a negative effect of female age at which older females have a higher reproductive rate (z=-3.19, p=<0.001). There also was an optimal age at which males were faster at producing their first litter (z=2.03, p=<0.05).

**Figure 2.**
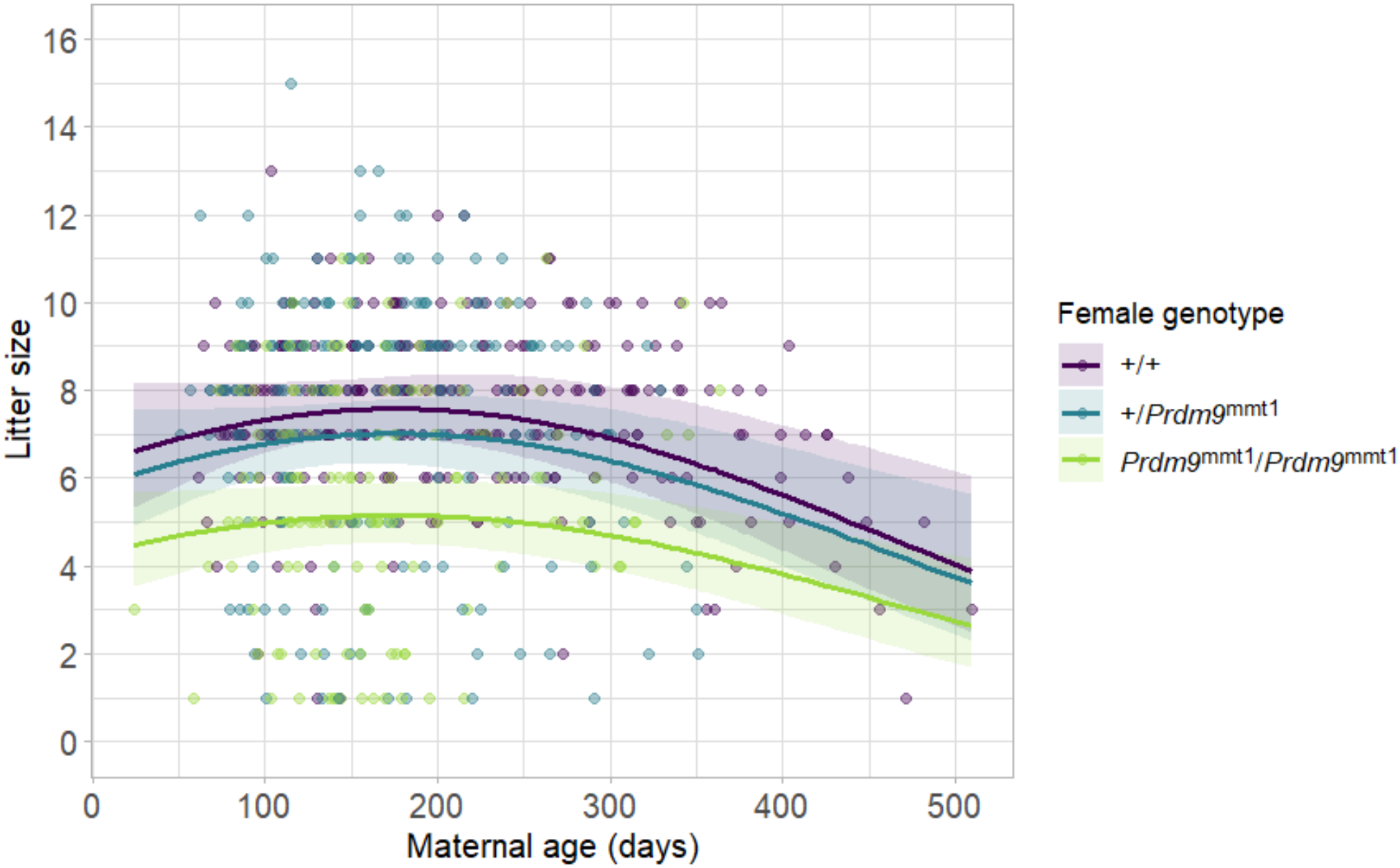
Litter size (points) and model predictions (lines; shaded ribbons indicate 95% confidence intervals) as a function of maternal age and *Prdm9* genotype.

#### Latency to birth

Regardless of sex, parental genotype did not influence the latency to first birth, which averaged 27.6 ± 12.32 days. Crosses with *t-Prdm9^mmt1^*/*t-Prdm9^mmt1^* (z=1.14, p=0.25) and +/*t-Prdm9^mmt1^*(z=-0.82, p=0.41) did not differ from +/+ females, and respectively produced litters at 26.1 ± 3.17, 22.56 ± 2.5 and 23.9 ± 2.4 days after being paired. Similarly, crosses with +/*t-Prdm9^mmt1^* males and +/+ (z=0.71, p=0.48) males did not differ in latency.

#### Inter-birth interval

Regardless of sex, parental genotype did not influence the latency to first birth, which averaged 25.9 ± 7.6 days. Crosses with *t-Prdm9^mmt1^*/*t-Prdm9^mmt1^* (z=0.59, p=0.56) and +/*t-Prdm9^mmt1^*(z=0.14, p=0.89) did not differ from +/+ females, and respectively produced litters every 26.1 ± 1.4, 25.6 ± 2.4 and 25.5 ± 1.2 days. Similarly, crosses with +/*t-Prdm9^mmt1^* males and +/+ (z=-1.07, p=0.28) males did not differ in latency.

### Male testis weight and sperm count

Sperm counts were low in *t-Prdm9^mmt1^/t-Prdm9^mmt1^* (Fig. 3.a.), with four males having no sperm at all. On average, and excluding males without sperm, *t-Prdm9^mmt1^/t-Prdm9^mmt1^* had 2.81 million sperm/mL (N=14), 71% lower than the sperm count of +/*t-Prdm9^mmt1^* with 9.81 million/mL (N=25), and 78% lower than the sperm count of +/+ with 12.73 million sperm/mL (N=20). Each genotype differed significantly from the others: *t-Prdm9^mmt1^/t-Prdm9^mmt1^* had lower counts than both +/+ (z= −7.04, p=<0.001) and +/*t-Prdm9^mmt1^* males (z=-5.16, p=<0.001), and +/*t-Prdm9^mmt1^* had lower counts than +/+ males (z=-3.01, p=<0.01).

**Figure 3.**
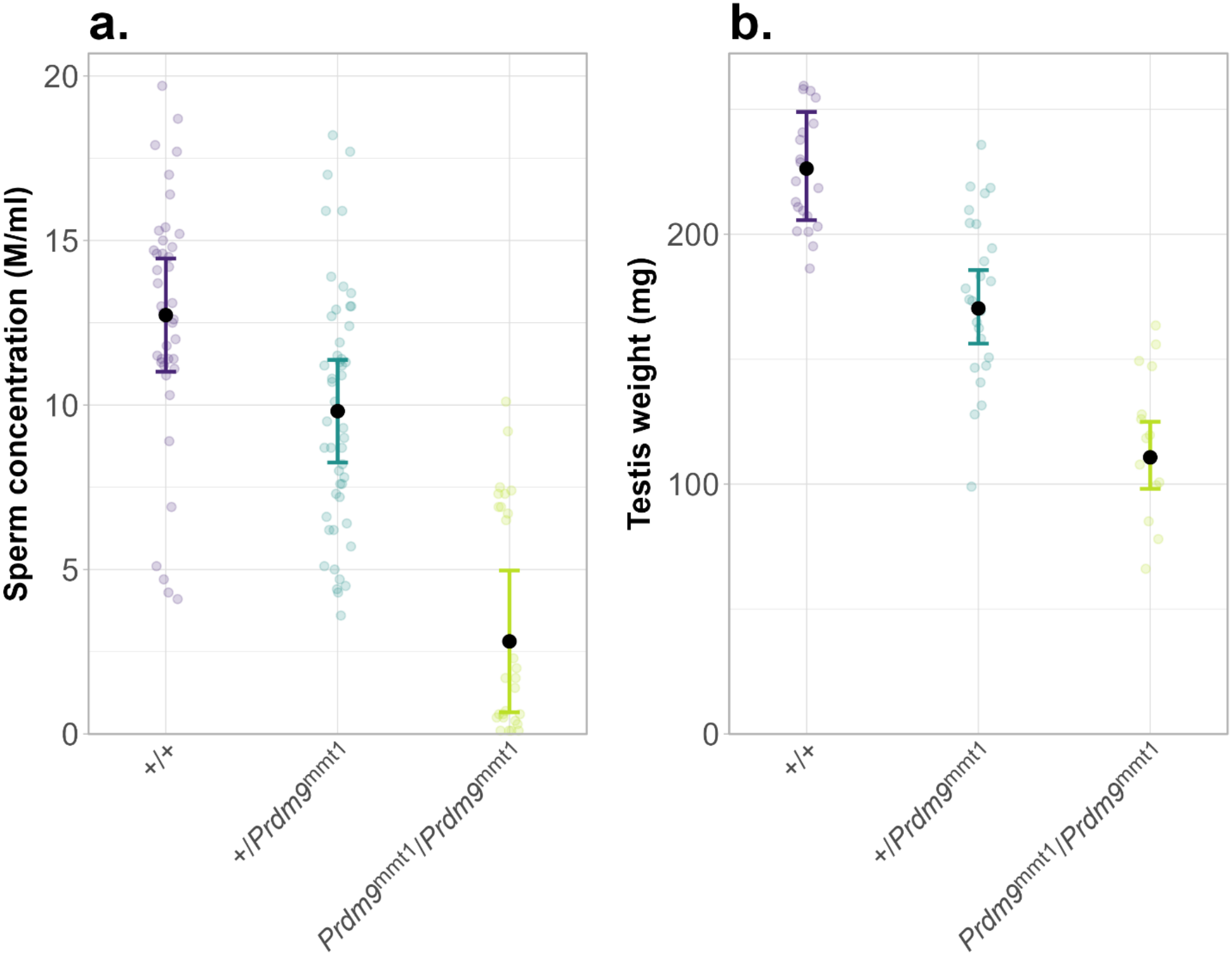
Concentration of sperm cells (Million/ml) (a.) and paired wet testis weight (mg) (b.), as a function of the male Prdm9 genotype.

Testis weight was also reduced in *t-Prdm9^mmt1^/t-Prdm9^mmt1^* (Fig. 3.b.). Paired wet testis weight in *t-Prdm9^mmt1^/t-Prdm9^mmt1^* averaged 110.71 mg (N=14), 51.1% smaller than +/+ at 226.3 mg (N=20), and 35% smaller than +/*t-Prdm9^mmt1^* at 170.32 mg (N=25). Each genotype differed significantly from the others: *t-Prdm9^mmt1^/t-Prdm9^mmt1^* had lower weights than both +/+ (z=-8.91, p=<0.001) and +/*t-Prdm9^mmt1^* males (z=-5.76, p=<0.001), and +/*t-Prdm9^mmt1^* had lower weights than +/+ males (z=-5.25, p=<0.001).

## Discussion

According to the *Prdm9* Red Queen intragenomic model, old *Prdm9* alleles are predicted to cause loss of fertility (Baker et al. 2023; Genestier et al. 2024). We therefore predicted that mice homozygous for the *Prdm9^mmt1^* allele should have reduced fertility in both sexes. We confirmed the *Prdm9^mmt1^* allele and then using controlled breeding crosses, we found that *Prdm9^mmt1^* homozygotes had strongly reduced fertility compared to wildtypes. Females had substantially smaller reproductive rates and litter sizes, while males were fully sterile, with zero or very low sperm counts and small testes. Heterozygous females and males had normal offspring counts compared to wildtypes, but males had lower sperm counts and smaller testes than wild-types. The *Prdm9^mmt1^* allele was not associated with body size, or other measures of reproductive performance, such as patterns of reproductive senescence, latency to first reproduction after mating, or latency to the birth of the subsequent litter. These results support a specific association between the *Prdm9^mmt1^* allele and severely reduced fertility in both sexes, consistent with the role of *Prdm9* in successful gamete formation in mice.

*Prdm9^mmt1^* is an old allele thought to have evolved up to 3 million years ago (Silver 1985; Morita et al. 1992; Kelemen and Vicoso 2018; Swanepoel et al. 2025) with an evolutionary history dominated by recombination suppression within the *t* haplotype, which trapped the *Prdm9^mmt1^* allele and preserved it, preventing it from being recombined or eliminated by selection. This history is considerably longer than the number of 10 to 100,000 generations estimated to be required for the erosion of the targets of a *Prdm9* allele (Lesecque et al. 2014), given a generation time of 9 months in wild house mice (Manser et al. 2011). Averaging nearly 95% inheritance, the very strong drive of the *t* haplotype allows it to persist and even spread despite its homozygous and heterozygous fitness costs (Bruck 1957; Burt and Trivers 2008; Lindholm et al. 2016), creating ideal conditions for preservation of deleterious alleles. Instead of being a passive passenger, *Prdm9* could have played an active role in the evolutionary history of the *t.* Decay in function of *Prdm9^mmt1^* over time could have selected for ever stronger drive, as a response to increased fitness costs leading to lower drive frequencies within populations, and potentially influencing the accumulation of drive loci. This decay could also have enhanced selective pressure to suppress the driver, fueling an intragenomic Red Queen between driver suppression and enhancement. Further, *Prdm9*-associated fitness costs could have driven the evolution of lethal *t* variants from steriles. We found that fitness costs of sterile *t* variants are higher than those previously modelled (Boven and Weissing 1999; Munasinghe and Brandvain 2024; Birand et al. 2026) which increases the advantage of carriers of lethal *t* variants in avoiding maternal investment into sterile (male) and semi-sterile (female) homozygous *t* offspring. From an evolutionary view, it is surprising that no other *Prdm9* variants have been found within the *t* haplotype (Kono et al. 2014; AbuAlia et al. 2024). Lack of variation is not a feature of *t* haplotypes in general, as two variants collected only 100 km apart showed considerable sequence divergence within non-recombining regions (Runge et al. 2024). This lack of variation remains unexplained.

Recombination suppression within the *t* haplotype, which preserved *Prdm9^mmt1^,* has the disadvantage in practice that other genes are in full linkage disequilibrium with *Prdm9^mmt1^*, making causal inference difficult. In previous studies, the correlation between carrying two copies of the *t* haplotype and male sterility has been attributed to overdosage of products of transmission distorter loci (Lyon 1986; Olds-Clarke 1997). Distorter loci function as poisons in a poison-antidote system (Herrmann et al. 1999; Burt and Trivers 2008), the effects of which are to impair sperm motility post-meiotically. This occurs by hyperactivation of a sperm motility kinase through multiple pathways, late in spermatogenesis (Herrmann et al. 1999; Bauer et al. 2005; Herrmann and Bauer 2012; Charron et al. 2019; Amaral and Herrmann 2021), but is not associated with a reduction in sperm number. Males that carry any two copies of the *t* haplotype have highly impaired sperm motility, are defective in oocyte penetration, and are sterile (Johnston 1968; Pilder et al. 2007; Olds-Clarke 1997).They are reported to have low numbers of sperm from the vas deferens and epididymus (Johnston 1968; Olds-Clarke and Johnson 1993),and smaller testes (Johnston 1968), effects which we have confirmed, and variable numbers of inseminated sperm (Bennett and Dunn 1967; Johnston 1968). These results are compatible with our hypothesis that *Prdm9^mmt1^* influences sperm numbers, whereas sperm motility defects are likely independent, and due to the *t*-linked distorters.

Our strongest evidence for the role of *Prdm9^mmt^* in fertility loss is its effects in both sexes, as the *t* haplotype’s drive mechanism is thought to only act during male spermiogenesis. The stronger effect on males than females that we observed is predicted by sexual dimorphism in mammals of meiotic regulation processes, which tend to be stricter in males than females (Huang and Roig 2023). In general, meiosis is meticulously regulated to prevent the formation of defective gametes. During the pachytene stage, a “checkpoint” is established by at least two distinct mechanisms that monitor gamete recombination and synapsis. In response to persistent defects, the checkpoint then activates apoptosis to cull defective meiocytes. In mutant mice strains that are meiosis-deficient, spermatocytes of males are arrested at the pachytene stage, then culled, leading to sterility. In females, defective meiotic prophase I events lead to partial arrest of mutant oocytes, with some progressing through meiosis to form unbalanced oocytes due to chromosomal abnormalities (Reinholdt and Schimenti 2005; Daniel et al. 2011; Felipe-Medina et al. 2020). We found that *Prdm9^mmt1^*/*Prdm9^mmt1^* females were highly variable in fertility, ranging from full sterility to full fertility. In males, there was considerable variation in sperm numbers, although at the lower end of the distribution. The cause of this variation in both sexes is unclear. Stochasticity in the formation of aneuploid gametes could play a role. Further, Baker et al. (2023) proposed that after erosion, old *Prdm9* alleles are restricted to weak-binding sites, thereby reducing the probability of symmetric DSBs. Speculatively, a further possibility is genetic variation between individuals in *Prdm9*-independent recombination mechanisms, as has been found between mice of different inbred strains (Brick et al. 2012; Mihola et al. 2019; Powers et al. 2020). Further work could experimentally test the role of *Prdm9^mmt1^* in hotspot location, DSBs, chromosome synapsis and sperm counts by comparing mice differing only in having an old *Prdm9 ^mmt1^* or a new allele. A genetic mapping approach could help to decipher causes of fertility variation in *Prdm9^mmt1^* homozygotes, and a life history analysis could test whether *mmt1* homozygosity is associated with increased lifespan, like the increased longevity of sterilised mammals including mice (Jiang et al. 2023; Garratt et al. 2026).

Heterozygous fertility costs were detected in males, with incomplete dominance of wildtype *Prdm9 o*n sperm counts. This provides relevant data for modelling phenotypes of new/old-allele heterozygotes (see Baker et al.(2023) and Genestier et al.(2024). We found that these reduced sperm numbers did not result in significantly lower fertility in monogamous matings, but they could cause a sperm competition disadvantage in polyandry (Parker 1990; Lüpold and Fitzpatrick 2015).

## Conclusions

We found that *Prdm9^mmt1^* homozygosity is associated with costs that cannot be explained by *t-*related distorter effects alone. We consider these findings important for the following reasons: 1) they confirm the prediction of the Red Queen *Prdm9* model of selection against old *Prdm9* alleles because of fertility costs and suggest *Prdm9^mmt1^*/*Prdm9^mmt1^* as a new system for studying *Prdm9* function in mice. 2) They raise the question of how *Prdm9^mmt1^* avoids mutational decay. *t* haplotype variants show considerable genetic differentiation (Kelemen and Vicoso 2018; Runge et al. 2024), contrasted by a lack of variation in its *Prdm9* allele. 3) They cast light on the evolutionary history of both the *t haplotype* and *Prdm9*, providing an example from a selfish genetic element of the capture and preservation of a functionally important allele that probably once was advantageous, but later became deleterious. 4) They show female-specific fertility costs that were previously unknown in the *t^w2^* variant. These fertility costs are important in evolutionary biology models but also in applied studies investigating use of *t^w2^* to spread sterility through island house mouse populations as a replacement for the use of rodenticide (Campbell et al. 2015; Leitschuh et al. 2018; Manser et al. 2019; Gierus et al. 2022; Manser and Lindholm 2026 Oct 16). Incorrect modelling of fertility costs of *t* homozygotes and heterozygotes is likely to affect eradication forecasts and potential use of these methods.

## Data Availability

Data and code will be made available on the journal’s Figshare repository. We have not yet generated a DOI.

## Acknowledgements

We thank Jari Garbely for his genotyping work, technicians Bruce Boatman, Nicolas Pruvost, Adrienne Specker, and Britta Walkenhorst, for their daily work in caring for mice and supporting our projects; our veterinarian Glauco Camenisch for assisting us in ensuring the wellbeing of our mice; Prof. Dr. Barbara König for her support and discussions and for having established the wild house mouse strain, and Megan Serr and John Godwin for donating males of the *t^w2^* strain.

We disclose that generative AI (Claude, Sonnet 5.5, by Anthropic) was used to refine and generate the R code for our graphical abstracts and figures. The authors validated the accuracy of the resulting images and figures.

## Funding

This work was supported by the Swiss National Science Foundation (grant 310030_189145) to Anna Lindholm.

## Conflicts of interest

We declare no conflicts of interest.

## Author contributions

S.F., A.L. and A.M. designed the project. S.F. led data analysis with input from A.L. and A.M. S.F. wrote the initial draft of the manuscript, with additional revisions by all authors. L.O-H. and J.C. performed *Prdm9* genotyping and analyses.

